# A microbial oasis in karstic caves: a metagenomic view of moonmilk microbiomes

**DOI:** 10.64898/2026.12.21.775579

**Authors:** André R. Soares, Sarah Eßer, Cristina Moraru, Lea Griesdorn, Indra Banas, Komal Kaur, Jörn Starke, Rainer Straub, Herbert Jantschke, Ivan Sugrue, David Hourigan, Alexander J. Probst

## Abstract

Moonmilk is an encrusted feature of cave walls found across Earth’s karstic caves made up of a porous calcium carbonate matrix permeated by water. Little is known of the diversity and function of microbial communities inhabiting moonmilk, namely their biogeochemical roles and ecology. Here, we present metagenomes generated for moonmilk across three caves in the Swabian Alps, Germany. Diverse MAGs (n=913) were found, spanning 39 bacterial and 5 archaeal phyla, and encoding functional potential to fix CO_2_ via the reductive tricarboxylic acid (rTCA), Wood-Ljungdahl (WL) and reductive glycine (rGly) cycles as well as oxidise CH_4_ via soluble and particulate methane monooxygenases (mmo). Potential for nitrite reduction to ammonia and oxidation of the latter was found, as well as for nitrate reduction. Genes for sulfur oxidation and reduction, and thiosulfate oxidation were prevalently encoded in MAGs, suggestive of a steep redox gradient from this formation’s surface towards the host rock, and of prokaryotic metabolisms flexibly using varied electron acceptors. 58.4% of the most prevalent and abundant MAGs were predicted as hosts of viral genomes. Auxiliary metabolic genes (AMGs) found in viral genomes with hosts suggest horizontal gene transfer (HGT) of toxin-encoding genes targeting prokaryotic translational machinery. The identification of multiple antiviral defense systems from MAGs and diverse, largely unknown biosynthetic gene clusters (BGCs) with antimicrobial activity, indicates that moonmilk microbial communities should engage in microbial warfare to overcome nutrient limitation. Moonmilk microbiomes are expected to propel biogeochemical cycling while faced with microbial warfare at the interface of the subsurface and atmosphere.

## Introduction

About 15% of Earth’s surface, around 76.5 million km², hosts limestone rock, or karst, with up to 21.6% of Europe’s area being covered by this kind of rock [1]. Karstic landscapes are most often characterized by the presence of caves, which can deepen, e.g., the Krubera-Voronya cave in Abkhazia (Georgia), reaching depths of 2,224m [2], and extend horizontally, as Mammoth cave in Kentucky (USA), which has been mapped to 640 km of horizontal extension [3]. The formation of karstic caves in Earth’s terrestrial crust is driven mostly by the dissolution of calcium carbonate (CaCO_3_) in limestone host rock. The re-precipitation of dissolved CaCO_3_ over up to thousands of years forms widely known (primary) mineral deposits (speleothems, from the Ancient Greek *spelaion* for “cave” and *thema* for “deposit”) such as stalactites and stalagmites (often joined together as columns).

Moonmilk is a secondary speleothem of “cream-cheese-like” consistency which encrusts large areas of karstic cave walls [4]. Characteristically, this formation consists of a complex porous matrix of collapsed calcite fibers, which prokaryotic cells have been observed to colonize [4]. Water supersaturated in calcium ions permeates moonmilk, along with smaller amounts of nitrate and sulfate minerals [5]. Lining cave walls, moonmilk is continuous exposed to atmospheric gases (like N_2_, O_2_, CO_2_, CH_4_) exchanged between cave and the atmosphere, in a process named ‘cave ventilation’ [6]. A recent study by Martin-Pozas et al. (2022) evidenced emerging roles of moonmilk in CO_2_ and CH_4_ fixation in caves - up to −0.03 μmol·m^−2^·s^−1^ and −1.58 nmol·m^−2^·s^−1^, respectively [7]. These atmospheric gases were posed to be fixed as a direct product of the activity of moonmilk microbiomes likely via the Calvin-Benson-Bassham cycle and aerobic methanotrophy, although these processes were not directly linked to genomes and enzymatic machinery [7].

Previous studies have further demonstrated carbon fixation roles for microbes isolated from a range of karstic cave microenvironments, highlighting Actinomycetota, Gammaproteobacteria and Bacillota as some of the main microbial players in this process, which can directly or indirectly affect CaCO_3_ deposition, and ultimately play a role in speleogenesis [8–12]. This highlights the as-yet largely unaccounted for roles of karstic caves microbiomes in global biogeochemical cycling of carbon and nitrogen, mirrored in moonmilk found in lava tubes and their microbiomes [13–15]. Beyond this, a number of antibiotic-producing bacterial strains have been isolated from moonmilk, possibly explaining its historical use as antiseptic in several karstic regions around the world [16, 17]. While this secondary speleothem has proven to be a source of diverse and often novel antibiotics (e.g., lanthipeptides), little is known of the roles that microbes play in the moonmilk formation process. Current information on the functional potential of moonmilk microbiomes stems from the genomic exploration of preponderantly bacterial isolates [5, 18, 19]. However, despite the insights gained on prokaryotic taxonomic and functional via cultivation efforts and 16S rRNA gene metabarcoding in this micro-environment, the biogeochemical and biotechnological potential of moonmilk microbiomes beyond cultivation and marker gene profiling is as-yet unexplored.

In this study, we provide the first metagenomics-based insight of moonmilk microbiomes sampled in three karstic caves in the Swabian Alps, southern Germany. We recovered 913 of metagenome-assembled genomes and explored their taxonomic diversity and functional potential, namely towards cycling of carbon and nitrogen in an otherwise oligotrophic and dark environment. Leveraging infection histories, 3,392 of viral genomes were identified as infecting MAGs involved in carbon fixation, methane oxidation and nitrogen cycling. Further, auxiliary metabolic genes (AMGs) present within genomes of viruses infecting key MAGs encode for e.g., production of multiple toxins, which together with a wide variety of defense systems found in prokaryotic genomes suggests ongoing microbial warfare. A wide range of biosynthetic gene clusters (BGCs) with antimicrobial and other functions were identified in recovered MAGs which expand the biotechnological potential of this cave formation. Moonmilk represents an underexplored critical zone microenvironment whose prokaryotic diversity as captured in this study suggests complex microbial ecology with significant implications for global biogeochemical cycling.

## Materials and Methods

### Moonmilk sampling

Active and dried moonmilk was sampled in Montmilchpalast (MMP), Bermilchgrotte (BMG) and Pfingstberghöhle (PBM) caves (**Figure 1**) in the Swabian Alps (Baden-Wüttenberg, Germany) using sterilized metal spoons (given the “cream-cheese-like” (Barton & Jurado 2007) consistency of the moonmilk) and preserved in 50mL Falcon tubes, being immediately stored in hermetically contained dry ice and kept frozen until DNA extraction in the laboratory.

**Figure 1:**
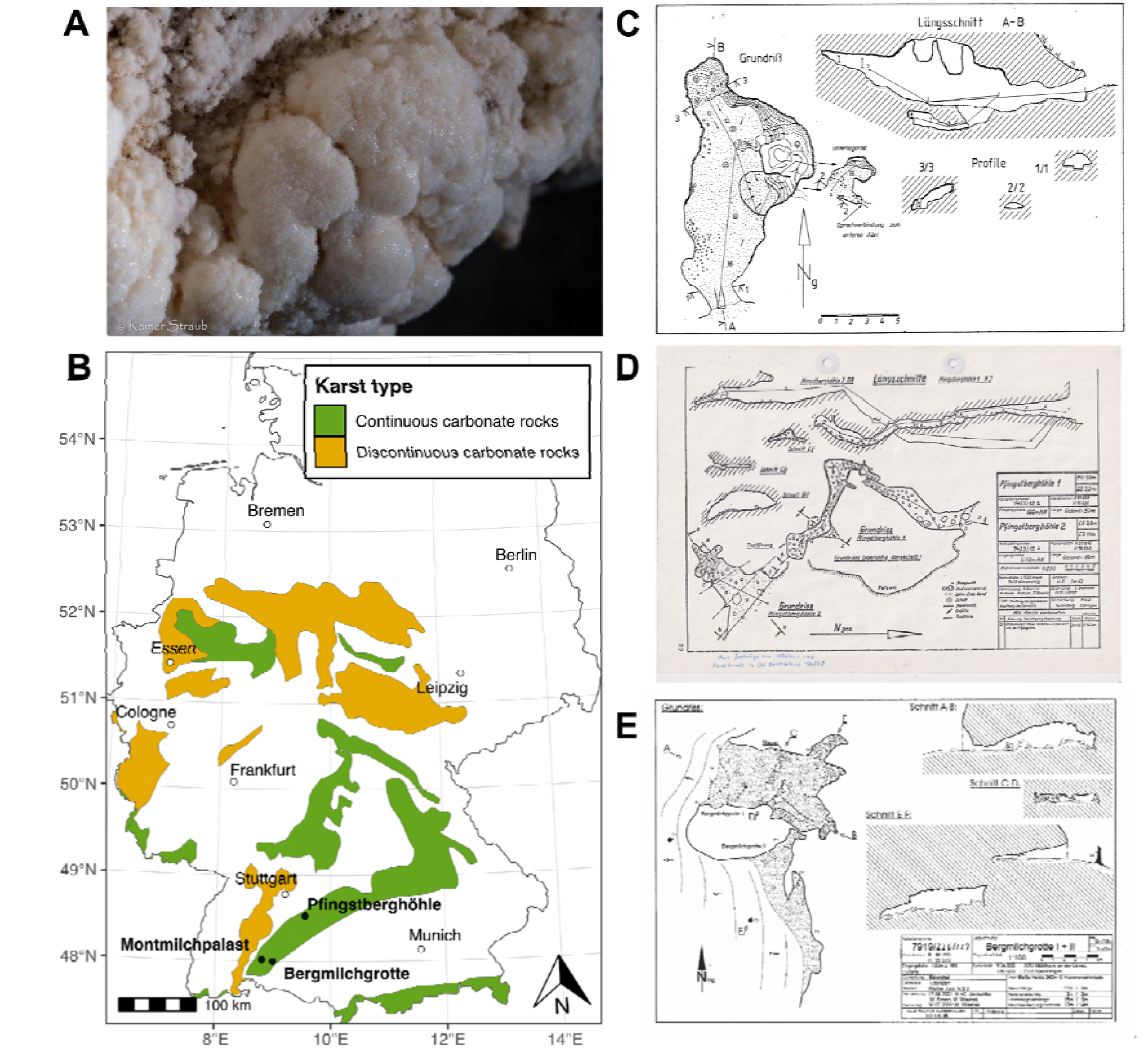
(A) Aspect of active moonmilk on a cave wall. (B) Map of german karstic areas as per World Karst Aquifer Map (WOKAM), highlighting sampled caves (black points, bold text labels) major German cities (empty points). Topographic top-view maps of Montmilchpalast (C) Pfingstberghöhle (D) and Bergmilchgrotte (E) caves, highlighting dimensions of vertical sections of relevant rooms and their features, as provided by the Landesverband für Höhlen- und Karstforschung Baden-Württemberg e.V..

### DNA extraction, sequencing and assembly

DNA was extracted from 1g of sample using the DNeasy PowerMax Soil Kit (QIAGEN) and eluted to a final volume of 50 μL via ethanol precipitation using a glycogen carrier. 100 ng of DNA were used as input to library preparation using the Illumina DNA Prep, (M) Tagmentation kit and sequenced on a NovaSeq 6000 platform (2 x 151 bp). Following the transfer of short-read sequencing data to local Ubuntu (20.04.4 LTS) servers, quality-control was performed as such: known Illumina sequencing controls were removed using BBduk v37.09 (https://sourceforge.net/projects/bbtools/) and short reads were trimmed using windowed adaptive trimming via sickle v1.33 (https://github.com/najoshi/sickle). To estimate k-mer-level diversity and diversity coverage at read level, Nonpareil3 v3.4.1 (https://github.com/lmrodriguezr/nonpareil, [20]) was employed by subsampling 1,000,000 sequences and using a k-mer size of 24 bp. metaSPAdes v3.15.5 (https://github.com/ablab/spades, https://www.ncbi.nlm.nih.gov/pmc/articles/PMC5411777/) was then used to assemble quality-controlled reads into scaffolds under default parameters, after which only those scaffolds larger than 1,000 bp were kept.

### Scaffold annotation and binning

Quality-filtered reads were mapped to assembled scaffolds to allow for scaffold coverage calculation using bowtie2 v2.3.5.1 (https://bowtie-bio.sourceforge.net/bowtie2/index.shtml, https://www.nature.com/articles/nmeth.1923) and an in-house ruby script (https://github.com/ProbstLab/uBin-helperscripts). Genes were predicted from scaffolds using prodigal v2.6.3 (https://github.com/hyattpd/Prodigal, [21]) by setting the following parameters: “-m -p meta”. The resulting amino acid sequences were annotated using diamond v2.0.15 (https://github.com/bbuchfink/diamond, [22]) with parameters “--fast -c 1 e 0.00001 -k 1 -p 8” against FunTaxDB v1.3 (https://zenodo.org/records/7180192#.Y6Mjn-LMLtN). rps3 genes were recovered from FunTaxDB annotations and leveraging Phylosift rps3 HMMs [23] and clustered at 99% similarity using USEARCH v10.0.240 [24], after which cluster centroid coverages were calculated with CoverM v0.6.1 (https://github.com/wwood/CoverM) in “contig” mode and standard parameters. Shannon diversity and Simpson dominance indices were calculated with the vegan R package [25]. Binning was performed with MaxBin2 v2.2.4 (https://sourceforge.net/projects/maxbin2/, [26]) with marker gene collections 40 and 107 and metabat2 v2.17 (https://bitbucket.org/berkeleylab/metabat/src/master/, [27]), after which a collection of non-redundant bins were generated using DAS_Tool v1.1.6 (https://github.com/cmks/DAS_Tool, [28]). Non-redundant bins were manually refined using uBin v0.9.20 (https://github.com/ProbstLab/uBin, [29]) and clustered to 99% similarity with galah v0.5.1 (https://github.com/wwood/galah, [30]) leveraging CheckM2 outputs.

### MAG annotation and metabolic pathway prediction

The final curated non-redundant 99% similarity bin collection was checked for completeness and contamination using checkm2 v1.0.2 (https://github.com/chklovski/CheckM2, [31]) and taxonomically classified using GTDB-tk v2.4.1 (https://github.com/Ecogenomics/GTDBTk, [32]) with GTDB release 226. Filtering of the resulting collection of non-redundant bins to retain only those 70% or more complete and 10% or less contaminated generated the (metagenome-assembled genome) MAG collection henceforth analyzed. CoverM v0.6.1 (https://github.com/wwood/CoverM) calculated coverage and relative abundance of MAGs across all metagenomes using “genome” mode and standard parameters. To identify and annotate the metabolic pathways present in each MAG, METABOLIC v4.0 was utilized with default parameters [33]. To accurately recover carbon fixation pathways from prokaryotic genomes, AutoFixMark (https://github.com/h-mori/AutoFixMark, [34]) was run on KOFAMScan (https://github.com/takaram/kofam_scan, [35]) KO annotations of predicted genes.

AntiSMASH (version 8.0.4, https://github.com/antismash/antismash) was run on 913 high-quality MAGs with the following paramaters “--clusterhmmer --cc-mibig --cb-general --smcog-trees --cb-knownclusters --rre --smcog-trees -genefinding-tool prodigal-m --tfbs” to predict biosynthetic gene clusters. BGCs were compared to the MIBiG database (version 4.0, https://mibig.secondarymetabolites.org/) using BiG-SCAPE (version 2.0.3, https://github.com/medema-group/BiG-SCAPE) with the paramaters “--include_singletons --cutoffs 0.3 0.5 0.7 0.8 0.9 --profiling” [36]. AntiSMASH’s knownclusterblast (KCB) was used to determine the novelty of BGCs compared with MiBIG (version 4.0) with no hits deemed a putative unknown BGCs. BGCs were clustered into a network at 0.3 via BiG-SCAPE based on distance score (0 to 1) between BGCs using Pfam composition, synteny and sequence similarity. A network cutoff value of 0.3 was chosen for the network analysis for an appropriate resolution between BGCs. The networks were visualized in Cytoscape v3.10.1 using the “prefuse force directed layout” and colored by BGC class and singletons removed for plotting purposes (n=1,692).

### Recovery of viral genomes and matching to prokaryotic hosts

To accurately identify viral scaffolds, DoViP (v1.2.2, https://github.com/CristinaMoraru/DoViP) was applied on virus predictions from: VIBRANT v1.2.1 (https://github.com/AnantharamanLab/VIBRANT, using databases Pfam release 32, KEGG March 2019 release and VOG release 94 [37]), VirSorter2 v2.2.4 (https://github.com/jiarong/VirSorter2, [38]), and geNomad v1.8.0 (https://github.com/apcamargo/genomad, database version 1.7 [39]). In a first step, DoViP split the viral sequences from the three predictors into two categories and processed them on two separate branches: i) non-integrated viral sequences (putative lytic viruses) and, ii) integrated viral sequences (putative proviruses). Then, it removed contaminating host sequences based on CheckV (version 1.0.3, [40]) predictions, and transferred contigs containing host sequences from the non-integrated to the integrated category. For further analyses were selected only non-integrated virus sequences fulfilling one of the following criteria: i) outputted by all three predictors and checkV completeness undetermined; ii) completeness of at least 20% predicted with the AAI-based high-confidence method by CheckV and outputted by at least one predictor; iii) completeness of at least 20% predicted with the AAI-based medium-confidence and HMM-based (lower-bound) methods by CheckV and outputted by at least two predictors; iv) 100% completeness predicted by CheckV (based on the presence of direct-terminal repeats or inverted-terminal repeats) and outputted by at least one predictor. Virus-host relationships were inferred by iPhoP v1.4.2 (https://bitbucket.org/srouxjgi/iphop/src, [41]), using the iPHoP_db_Jun25_rw reference database customised to include the 99% ANI collection of MAGs recovered in this study and 100% tANI clustered viral genomes. Only hits of DoVIP-uncovered viral genomes against MAGs recovered in this study were considered and included in this manuscript. Auxiliary metabolic genes (AMGs) were detected via CheckAMG (https://github.com/AnantharamanLab/CheckAMG) run under default parameters [42].

## Results and discussion

Short-read moonmilk metagenomes included in this study totalled 36.2, 156 and 62.9 Gbp for Bergmilchgrotte (BMG, n=2), Montmilchpalast (MMP, n=3) and Pfingstberghöhle (PBM), respectively. Estimations of read-level diversity for moonmilk metagenomes as per Nonpareil3 suggested overall moderately high coverage (ca. 70%) of microbial diversity across all samples (**Figure 2A**), which was negatively correlated with predicted Nd diversity, estimated up to 22.5, similar to soil environments [20]. Shannon diversity as estimated from 99% similarity rpS3 gene clusters was moderate, nearing values of 2, while overall Simpson dominance around 0.85 suggested balanced moonmilk microbial communities (**Figure 2B**). This was supported by prevalence analysis of class-level 99% similarity rpS3 clusters (**Figure 2C**), which showed that only small consortia of Acidobacteria, Pseudomonadota, Actinomycetota and Planctomycetota are found across more than 75% of samples while being relatively abundant.

**Figure 2:**
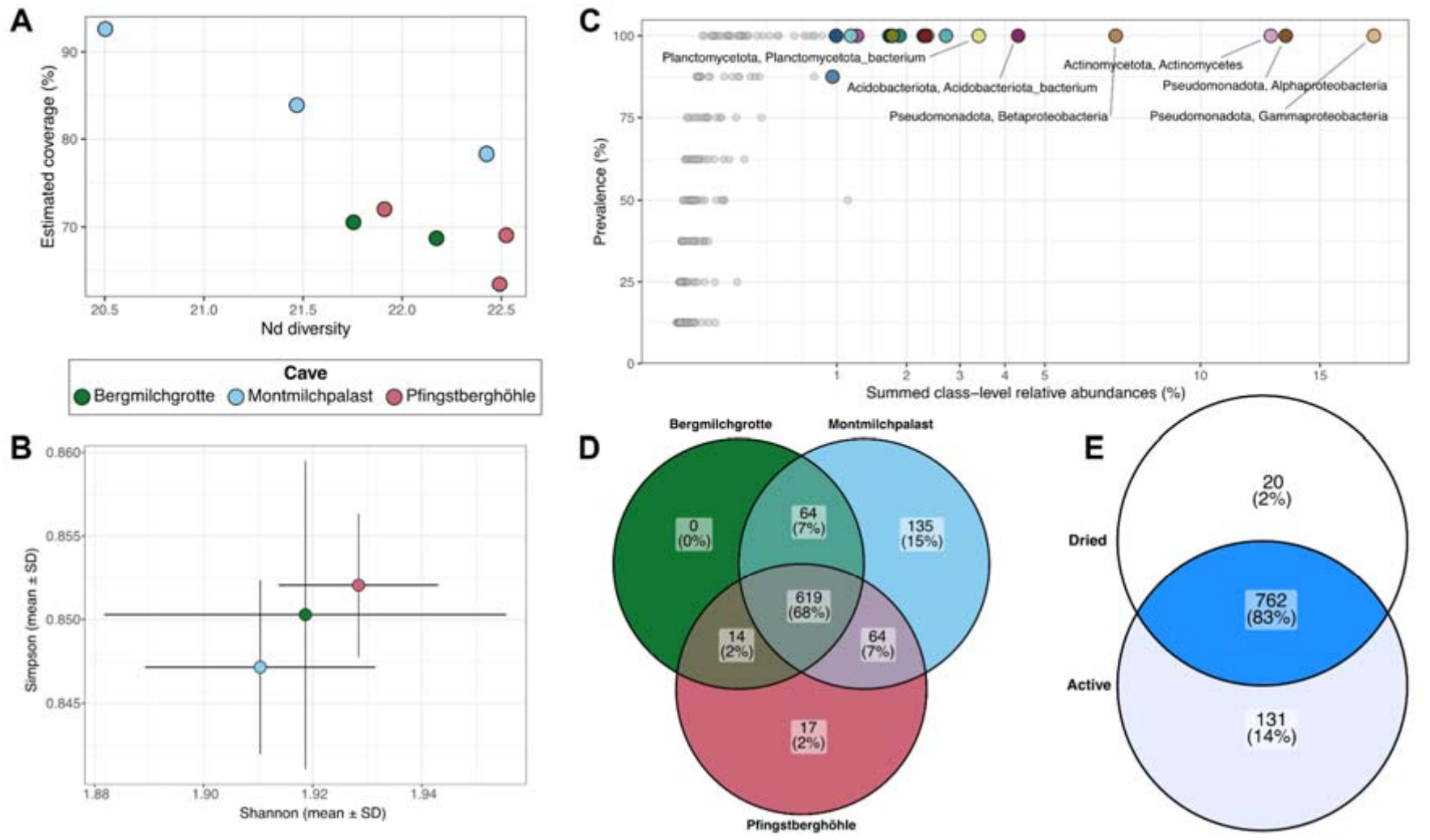
(A) Nonpareil3 estimated coverage (%, y-axis) and Nd diversity (x-axis) for each cave (coloured points). (B) Mean Shannon diversity (x-axis) and Simpson dominance (y-axis) per cave (colour), with standard deviations (line segments). (C) Prevalence (expressed in percentage of samples) of rpS3 99% similarity clusters (coloured according to phylum and class) plotted against their class-level relative abundance (x-axis). Only classes present in 75% or more samples and summing more than 1% relative abundance were coloured (remainder were coloured as grey and plotted as smaller points). Venn diagrams of rpS3 gene 99% similarity cluster absolute numbers and percentages (in parenthesis) across caves (D) and moonmilk status (E).

Large fractions of rpS3 gene clusters were shared across all caves (**Figure 2D**), with 86% of clusters shared across two or more caves. Similarly, regardless of moonmilk state (active or dry), 83% of rpS3 gene clusters were conserved. As such, neither cave origin or moonmilk state were predictive of microbial community assembly as per rpS3 gene or MAG abundance data, as highlighted via clustering of Bray-Curtis dissimilarities in **Figure S1**. This data suggests that microbial communities inhabiting moonmilk are generally not defined locally by the cave they inhabit or by the state (active or dried) of moonmilk. In lieu of metatranscriptomes or metaproteomes through which to infer the living and active fractions of these microbial communities from, we posit that the microenvironments in moonmilk select for similarly composed microbial communities across geography, thereby assembling a shared, discrete moonmilk microbiome.

A total of 913 high-quality (70% or more complete, 10% or less contaminated as per MIMAGs standards [43] see **Figure 3**) MAGs were recovered from moonmilk metagenomes following clustering at 99% similarity, representing 5 archaeal phyla (n=28 MAGs) and 34 bacterial phyla (n=885 MAGs). Pseudomonadota and Planctomycetota MAGs represented 37.8% (215 and 131, respectively, totalling 346 MAGs) of all recovered MAGs, followed by Acidobacterota, Actinomycetota and Chlorflexota (92, 67 and 67 MAGs, respectively). The presence of phylum Pseudomonadota in moonmilk was limited to classes Alphaproteobacteria and Gammaproteobacteria, respectively orders Rhizobiales (62 MAGs) and Burkholderiales (60 MAGs). Archaeal MAGs found in moonmilk were mostly affiliated to Thermoproteota (12 out of 28), all affiliated to class Nitrososphaeria. Across all caves, 70.4% of all MAGs presented GC% contents above 60%, while 69.9% had genome sizes larger than 3 Mbp (**Figure 3D**). Widespread high GC % and larger genome sizes, have been previously associated to r-strategies given lower cost proteomes (cheaper amino acids associated to GC-rich codons), with higher potential for horizontal gene transfer (HGT), which could contribute to increased survival rates under nutrient limitation nutrient limitation in unstable niches [44–46].

**Figure 3:**
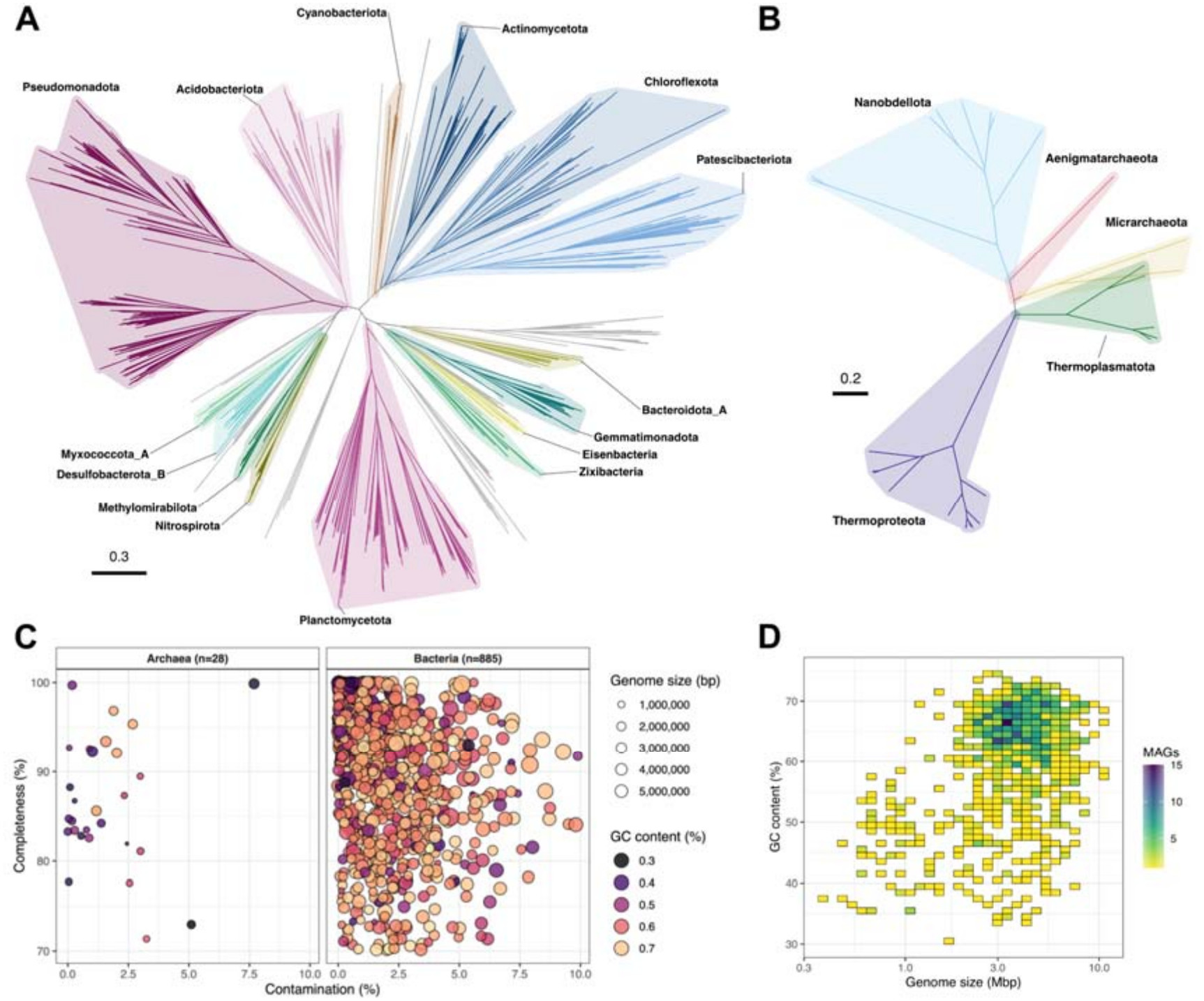
GTDB-tk phylogenetic trees of bacterial (A) and archaeal (B) MAG diversity found across all genomes (only the top 15 most abundant bacterial phyla were coloured, based on their summed normalized coverages). C) Overview of MAG quality across the dataset for bacteria and archaea (x-axis: contamination, y-axis: completeness, faceted by domain), with each point coloured according to MAG average GC% content and scaled in size proportionally to genome size. D) GC% content of all recovered MAGs (y-axis) plotted against their log-transformed mean relative abundances (x-axis), faceted by cave.

Metabolic predictions for the top 100 most abundant MAGs present in 75% or more of all samples (n=89, henceforth referred to as the core moonmilk microbiome), suggested multiple functional niches for moonmilk microbiomes (**Figure 4**). A small subset of the microbial community was found to be able to fix CO_2_ in moonmilk, namely five Nitrospirales (Nitrospirota) MAGs encoded for a complete reductive tricarboxylic acid (rTCA) cycle, which relies on oxygen-sensitive enzymes, suggesting anaerobic or microaerophilic niches for this consortia within deeper parts of moonmilk [47]. Varied MAGs affiliated to Actinomycetota, Chloroflexota and Gemmatimonadota, as well as one Gammaproteobacteria (Pseudomonadota) have the genetic potential to fix CO_2_ via the Calvin-Benson-Bassham (**Figure 4**, CBB) cycle, previously described to take place in the absence of light and potentially both aerobic, using oxygen as an electron acceptor, or anaerobically (using reduced sulfur compounds, ammonia or others) [48]. The aerobic reductive glycine pathway (rGly) was detected for two Actinomycetota orders (AC-14, Solirubrobacteraceae) as well as for multiple MAGs affiliated to Methylomirabilota order CSP1-6. Considering Archaea, five Nitrosospherales (Thermoproteota) MAGs present in all caves in abundances ranging 0.1-0.8% (see **Figure S2**) encoded for a complete 3-Hydroxypropionate/4-hydroxybutyrate (HP/HB) cycle [49]. Genetic potential found in Nitrosospherales MAGs suggests typical ammonia-oxidising archaea (AOA) aerobic metabolism in oxygen-depleted regions of moonmilk.

**Figure 4:**
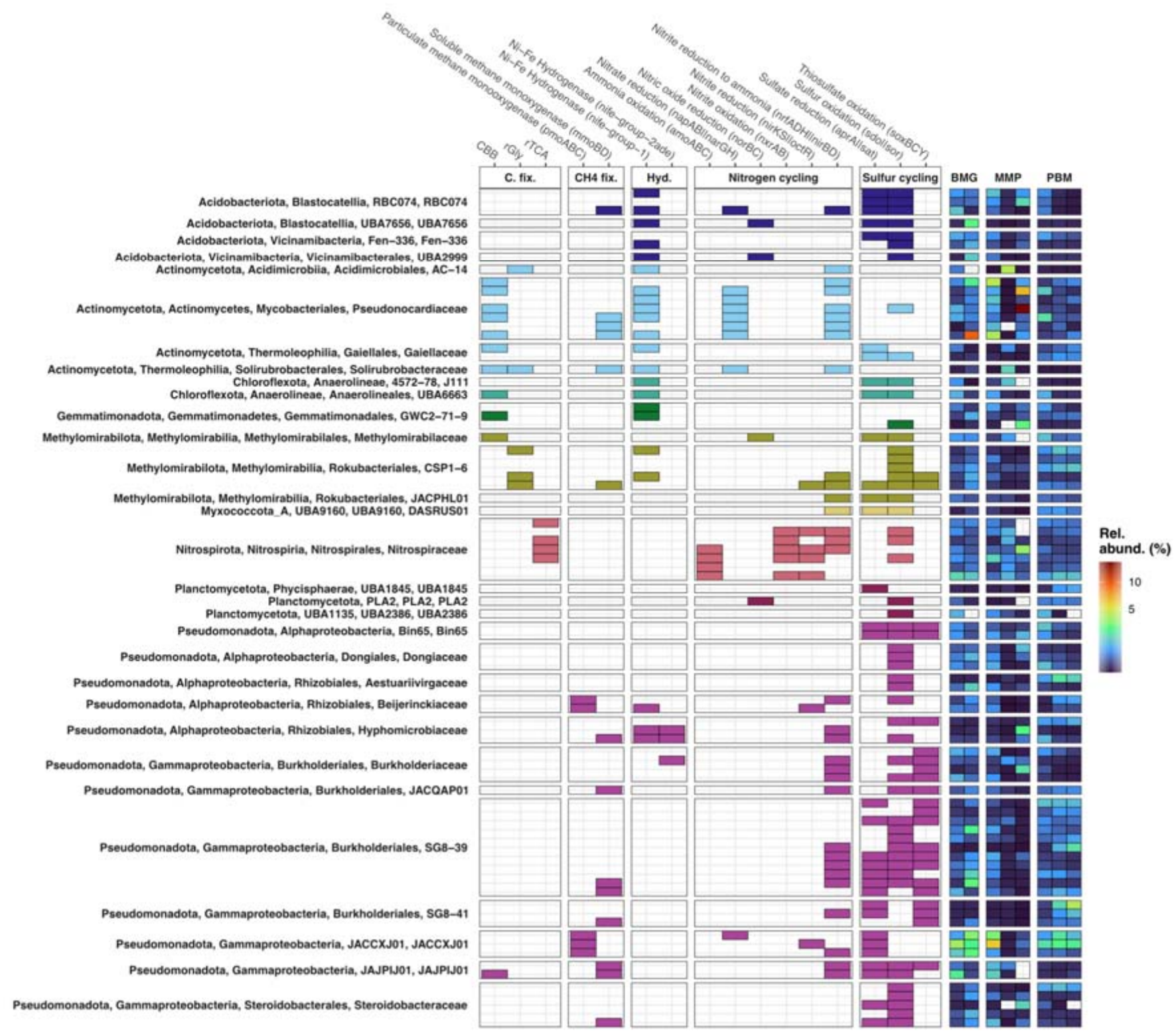
Metabolic pathway predictions (left-hand side, top x-axis) of the top 100 most abundant MAGs that were 75% or more prevalent across samples and their taxonomic affiliations (left-hand side text), given metabolic categories (x-axis facets), coloured by phylum. Relative abundances (%, right-hand side) of individual genomes (y-axis) across different caves (top x-axis labels). C./CH_4_ fix. = carbon/methane fixation, Hyd. = hydrogenases.

Nitrospiraceae MAGs (n=7) encoded for a commamox (complete ammonia oxidation) pathway, allowing for the oxidation of ammonia to nitrate, seemingly kickstarting the nitrogen cycle in moonmilk by making nitrate available for reduction by other members of the microbial community (**Figure 2**). Nitrate reduction to nitrite was encoded solely in Pseudonocardiaceae (Actinomycetota) MAGs, making nitrite available for reduction to nitric oxide by Nitrospiraceae MAGs. Functional potential was found across multiple clades for reduction of nitric oxide to nitrous oxide and finally to nitrogen gas, whose fixation via was largely undetected given the absence of any genes within the *nif* cluster in any MAGs except one Myxococcota, which was however only present in two caves at exceedingly low abundances (0.01-0.1%) [50]. 35 out 89 MAGs within the moonmilk core microbiome were predicted to be able to oxidise urea to ammonia via the ureABC gene cluster (**Figure S3**), indicating urea formed namely by the breakdown of arginine into urea in dead biomass can readily be utilized as an energy source the microbial community [51]. The presence of Ni-Fe hydrogenases affiliated to groups 1 and 2ADE in Hyphomicrobiaceae MAGs (Alphaproteobacteria) suggests that these could use chemical energy from inorganic sources such as H_2_, suggesting hydrogenotrophic dissimilatory nitrate reduction to ammonia (DNRA) by Hyphomicrobiales, given the detection of nrfADH and nirBD genes as well as groups 2-ADE and 1 hydrogenases [52].

Both reductive and oxidative components of the sulfur cycle were recovered from moonmilk MAGs (**Figure 4**). Most MAGs within the moonmilk core microbiome (53/89, 487/913 of all MAGs) encoded genetic potential to oxidize elemental sulfur (S_0_) to sulfate (SO_4_^3-^) via Sdo (sulfur dioxygenase) and Sor (sulfur oxygenase reductase) under aerobic conditions. Elemental sulfur (S^0^) in moonmilk may arise from weathering of iron sulfide minerals (FeS_2_) or from the reduction of H_2_S (hydrogen sulfide) to S^0^ in a transition zone between anaerobic to aerobic moonmilk [53]. A large amount of MAGs were identified as capable of dissimilatory sulfate reduction (sulfate to H_2_S) via Sat (ATP sulfurylase) and Apr (adenosine phosphosulfate Reductase), which takes place anaerobically. Sulfite (SO_3_^2-^) reduction to H_2_S under anaerobic conditions in moonmilk seems to be driven by a specific consortium of taxa that includes Casimicrobiaceae (Gammaproteobacteria) and DTKX01 (Thermoproteota). Thiosulfate (S□O□²□) oxidation to sulfate may take place both aerobically (Alphaproteobacteria, Burkholderiales, others) and anaerobically (Methylomirabilia) depending on oxygen availability - anaerobic taxa are posed to utilize electron acceptors other than oxygen, such as nitrate, nitrite or nitrous oxide. Methylomirabilia MAGs can additionally disproportionate thiosulfate to SO_4_^3-^ and bisulfide (HS^−^), being the only clade for which this biogeochemical step was detected. This suggests that thiosulfate is transformed in the aerobic and anaerobic regions of moonmilk.

Genomic potential for methane oxidation via both soluble and particulate methane monooxygenases (sMMO and pMMO) was found to be widespread across moonmilk MAGs (**Figure 4**). Within the core moonmilk microbiome, genes encoding pMMO were restricted to Beijerinckiaceae (Alphaproteobacteria) and JACCXJ01 (Gammaproteobacteria) orders. Alphaproteobacteria and Gammaproteobacteria include well-established methanotrophs that frequently codominate environmental sediments [54]. Members of the Beijerinckiaceae have been extensively characterized as active environmental methanotrophs, while the JACCXJ01 lineage is part of order Cand. Methyloligotrophaceae [55]. This candidate family was recently described as a prominent methanotrophic group in karstic cave sediments from southwestern China, where MAGs of Ca. Methyloligotrophic lineages were shown to possess dissimilatory nitrate and nitrite reductases that likely promote their fitness in essentially hypoxic sediments [12]. In contrast to pMMO distribution, the genomic potential for sMMO was identified across a wide variety of MAGs across Alpha- and Gammaproteobacteria, as well as within Mycobacteriales (Actinomycetota) [56].

We posit that there should be a significant spatial partitioning of electron donors (e.g., CH_4_, H_2_, reduced sulfur species, NH□□ derived from urea, and possibly Fe^2+^ from sulfide mineral weathering) and acceptors (primarily O_2_ at the moonmilk–air interface, NO□/NO□/N□O and oxidized sulfur species deeper within) along moonmilk. This redox gradient is posed to structure and to in part be structured by the moonmilk microbiome into metabolic microniches. At the moonmilk-air interface and within the first millimeters from the surface, oxygenated microhabitats should favor aerobic oxidation of sulfur, methane, and ammonia, while deeper microniches, closer to the host rock, support microaerophilic to anaerobic processes such as rTCA-based carbon fixation, sulfate/sulfite reduction, thiosulfate disproportionation, and nitrate- or nitrite-dependent respiration. Nitrification by AOA and comammox Nitrospiraceae has the potential to supply NO□^−^ that can be syntrophically reduced by other prokaryotes, linking nitrogen turnover directly to redox buffering and to the availability of alternative electron acceptors under low O_2_. Transformations of sulfur compounds across oxic–anoxic transition zones, can provide additional energy sources for microbial metabolisms deeper within moonmilk. These coupled processes have the potential to sustain chemoautotrophic carbon fixation and heterotrophic recycling in this cave formation under oligotrophic, dark conditions, while propelling a role for moonmilk in global biogeochemistry.

A total of 3,392 non-integrated viral genomes associated to class *Caudoviricetes* were recovered from moonmilk assemblies via DoVIP, of which 406 (11.9%) were predicted by iPhoP to have moonmilk MAGs as hosts given a minimum confidence score of 90%. Out of 89 MAGs within the moonmilk core microbiome, 52 were predicted to be infected by one or more viruses, with those affiliated to phyla Pseudomonadota, Acidobacteriota and Actinomycetota being the most frequent targets of viral infection (**Figure S4**). Specifically, one Acidobacterota MAG was predicted to be infected by up to 36 different viruses (both via iPhoP’s random forest classifier and matches to host CRISPR spacers), while seven Actinomycetota MAGs were targeted by 14 viruses, which all targeted more than one MAG strictly within that phylum. Reflective of this, moonmilk MAGs encoded for a wide range of defense systems, the majority being restriction modification (RM) and CRISPR-Cas systems (see **Figure S5**). Interestingly, 14 out of 17 Nitrospirota MAGs encoded for DS-24, a recently validated defense system containing PD-(D/E)XK phosphodiesterase and TomB domains distantly homologous to known defense systems [57]. Seven Actinomycetota MAGs encoded for up to 11 copies per genome of BGCs driving the predicted production of lanthipeptides with antiviral and antibacterial activity previously described as specific to this phylum and here only predicted for MAGs affiliated to that phylum [58]. Beyond this, a number of auxiliary viral genes (AVGs) were detected in genomes of viruses predicted to infect moonmilk MAGs, which encoded for host transcription activation, regulation and repression, as well as a number of toxins RelE-like, Doc-like, YdaS and one type II toxin-antitoxin system (PhD/YefM family, **Figure S6**). This suggests that microbial warfare and viral infection shape moonmilk microbial communities composition and structure, likely derived from the oligotrophic conditions pervasive within this speleothem, water availability and motility of microbial community members.

We uncovered a total of 6,245 biosynthetic gene clusters (BGCs) from 913 high-quality moonmilk MAGs, of which 90.2% were predicted to be unknown[1] [DH2] with no representatives similar to BGCs found in to MiBIG (**Figure 5A**). These BGCs varied greatly in functional diversity, as they spanned a total of 67 product types including terpene (n=1245), lassopeptide (n=116) and NRPS biosynthesis (n=559). A large number of BGCs had no known representatives in databases following clustering using Pfam composition, synteny and sequence similarity, often forming clusters solely composed of representatives recovered from metagenomes analysed in this study (*cf.* **Figure 5B**). 76.5% of bacterial moonmilk BGCs were encoded by the phyla Acidobacterota, Pseudomonadota, Planctomycetota and Actinomycetota, while a total of 209 BGCs were detected for archaeal classes DTKX01 (n=7, phylum Thermoplasmatota) and Nitrososphaeria (n=32, phylum Thermoproteota). The biosynthetic potential of global moonmilk represents a vast repository of uncharacterised compounds with future potential for varied applications, namely antimicrobial, antineoplastic, insecticidal compounds, amongst others.

**Figure 5:**
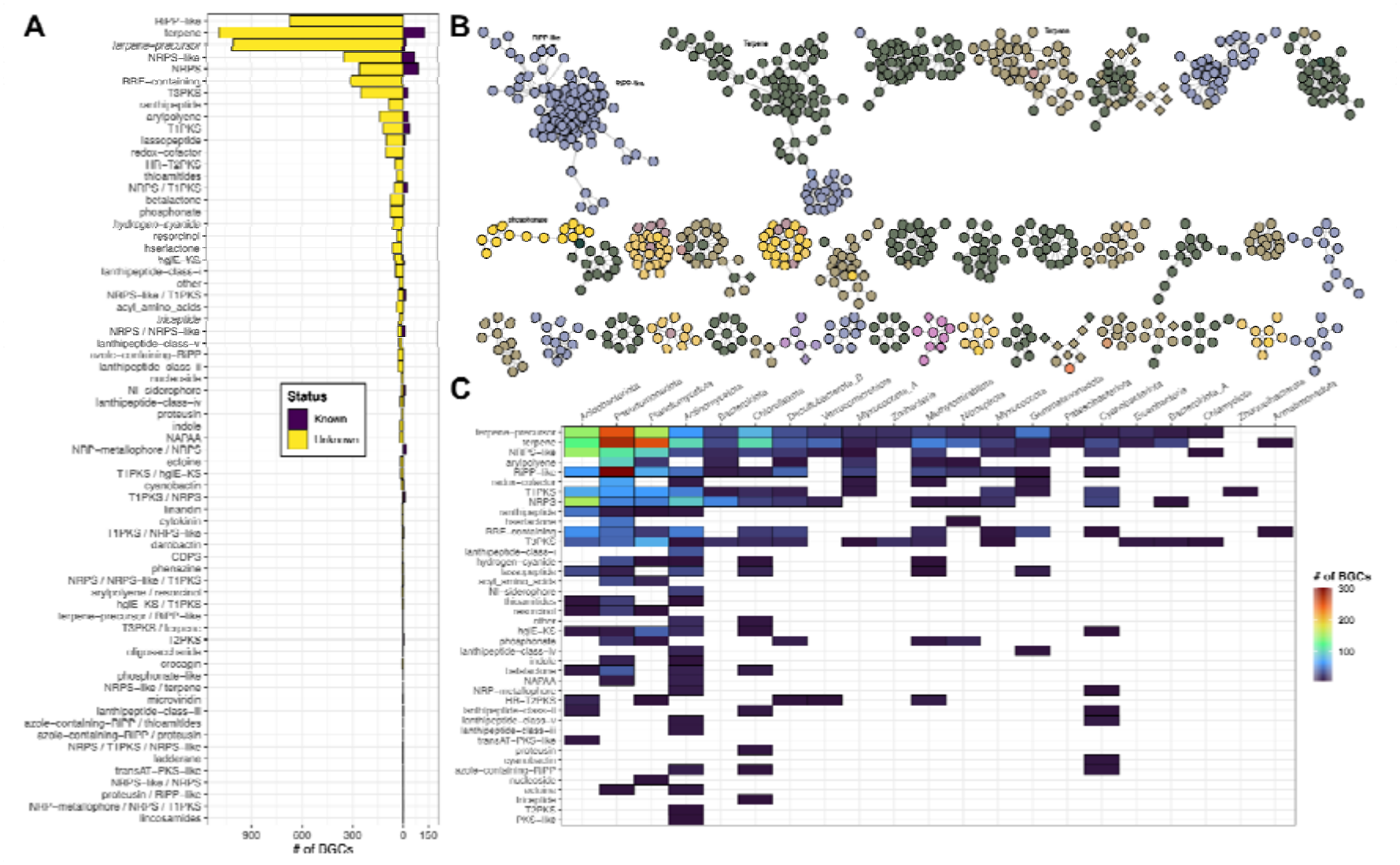
A) Biosynthetic gene cluster (BGC) novelty (colour) across antiSMASH protocluster types (y-axis) across all metagenomes. B) Network visualization of BGC novelty depicting relative distances of moonmilk (circles) against database (diamonds) hits, coloured by BGC type. C) Distribution of BGCs types (y-axis) per phylum (top x-axis) across all MAGs (only BGCs detected more than 4 times were considered).

In this study, we leverage 913 curated metagenome-assembled genomes to describe the diversity and function of moonmilk microbiomes for the first time. We find moonmilk is inhabited by a wide range of bacteria and archaea whose genomes encode multiple carbon fixation pathways, as well as the potential to transform and use nitrogen and sulfur compounds across a redox gradient, from the surface of this formation (aerobic) to the parts closest to the cave wall (anaerobic or microaerophilic). Defense systems encoded in MAGs along with high numbers of predicted infection by viral genomes suggest a dynamic microenvironment, in which microbial warfare might be further propelled by large numbers of new, as-yet unknown BGCs encoding a panoply of antimicrobial compounds. Taking into account the differing geographical densities of caves across different regions around the world, Earth’s underground cave volume can potentially reach thousands cubic kilometers directly or indirectly in contact with the atmosphere. Moonmilk is posed to line tens of square kilometers of cave walls across global karstic regions at the interface between the atmosphere and subsurface, potentially making this secondary speleothem a microbially-driven hub for carbon sequestration into the global subsurface. The prediction of widespread microbial warfare within moonmilk might further make it a key global reservoir for biotechnological discovery.

## Data availability

Sequencing data will be made available upon acceptance of the manuscript (submitted to ISME Communications on 19/12/2026).

## Funding

We acknowledge support by the German Research Foundation (DFG)—CRC 1439/1; project number 426547801 and European Research Council (ERC) Synergy Grant of 2023 for the project “Archean Park - Relicts of Ancient Cellular Biochemistry in High-CO2 Subsurface Ecosystems” (no. 101118631).

## Acknowledgements

We thank Ken Dreger for server administration, and Sabrina Eisfeld, Ines Pothmann, Michelle Moll and Maximilliane Ackers for administrative support.

## Contributions

A.R.S. initiated the project, collected samples, performed bioinformatics analyses and data visualization. K.K. performed DNA extraction. H.J. and R.S. provided access to the Montmilchpalast cave and support along with I.B. during the sampling process. A.J.P. provided funding, support in data analysis, and access to laboratories and informatics servers. A.R.S. and A.J.P. wrote the manuscript with input from the other co-authors.

## Disclosure of AI use

The authors disclose the use of the Claude Sonnet 5.5 AI within RStudio to expedite statistical analysis of data contained in this manuscript. AI was not used to write or improve writing quality throughout the manuscript.

## Notes

### Competing Interest Statement

The authors have declared no competing interest.

