## Supplementary figures and images for "A microbial oasis in karstic caves: a metagenomic view of moonmilk microbiomes"

### Figure S2

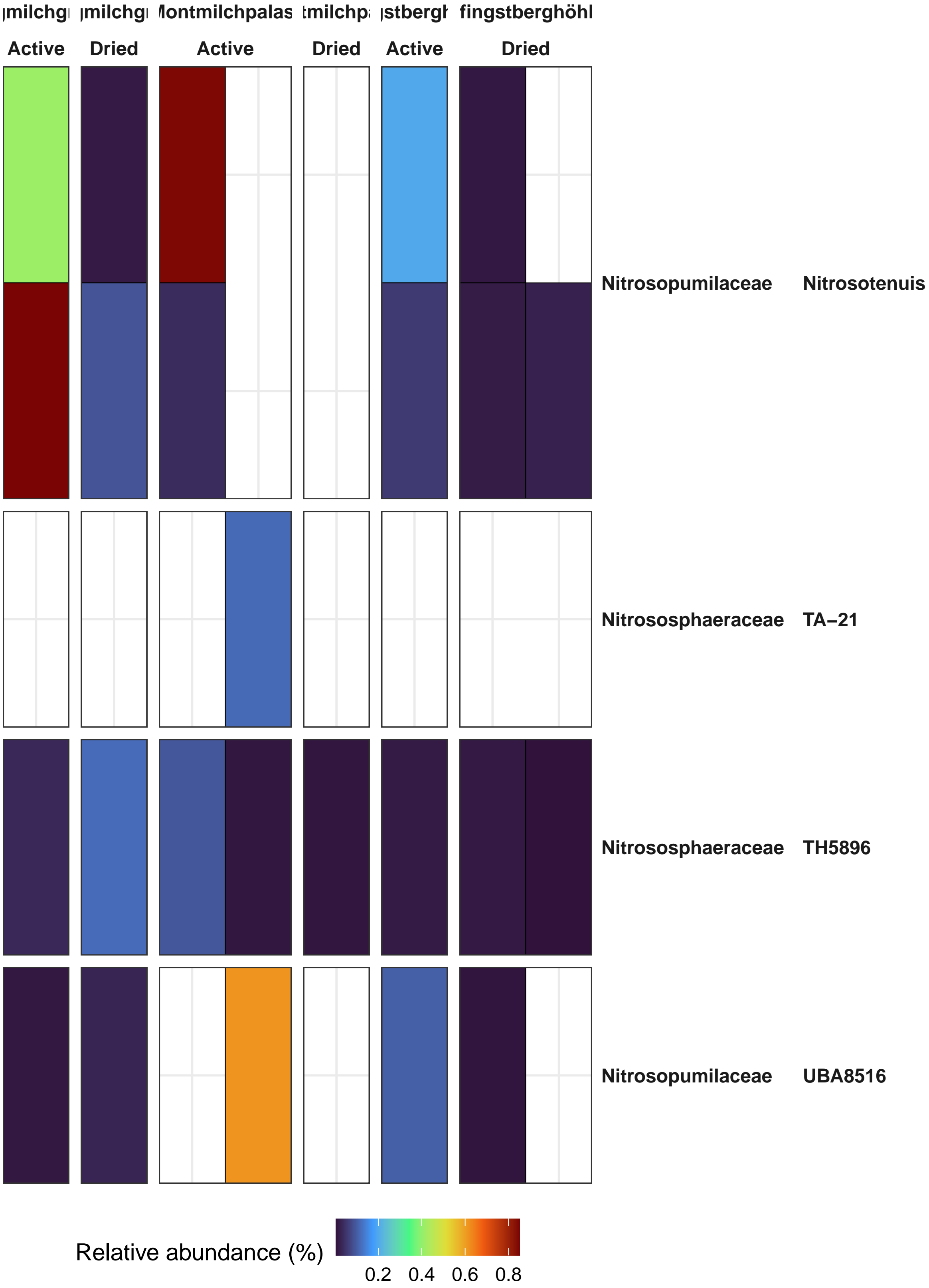

gmilchgr
Active
gmilchgr
Dried
Montmilchpalas
Active
tmilchpa
Dried
gstbergh
Active
fingstberghöhl
Dried
Nitrosopumilaceae Nitrosotenuis
Nitrososphaeraceae TA–21
Nitrososphaeraceae TH5896
Nitrosopumilaceae UBA8516
Relative abundance (%)
0.2
0.4
0.6
0.8

### Figure S3

#### Urease (ureABC) in the moonmilk core mi[illegible]

35 of 89 core MAGs encode ureABC (METABOLIC)

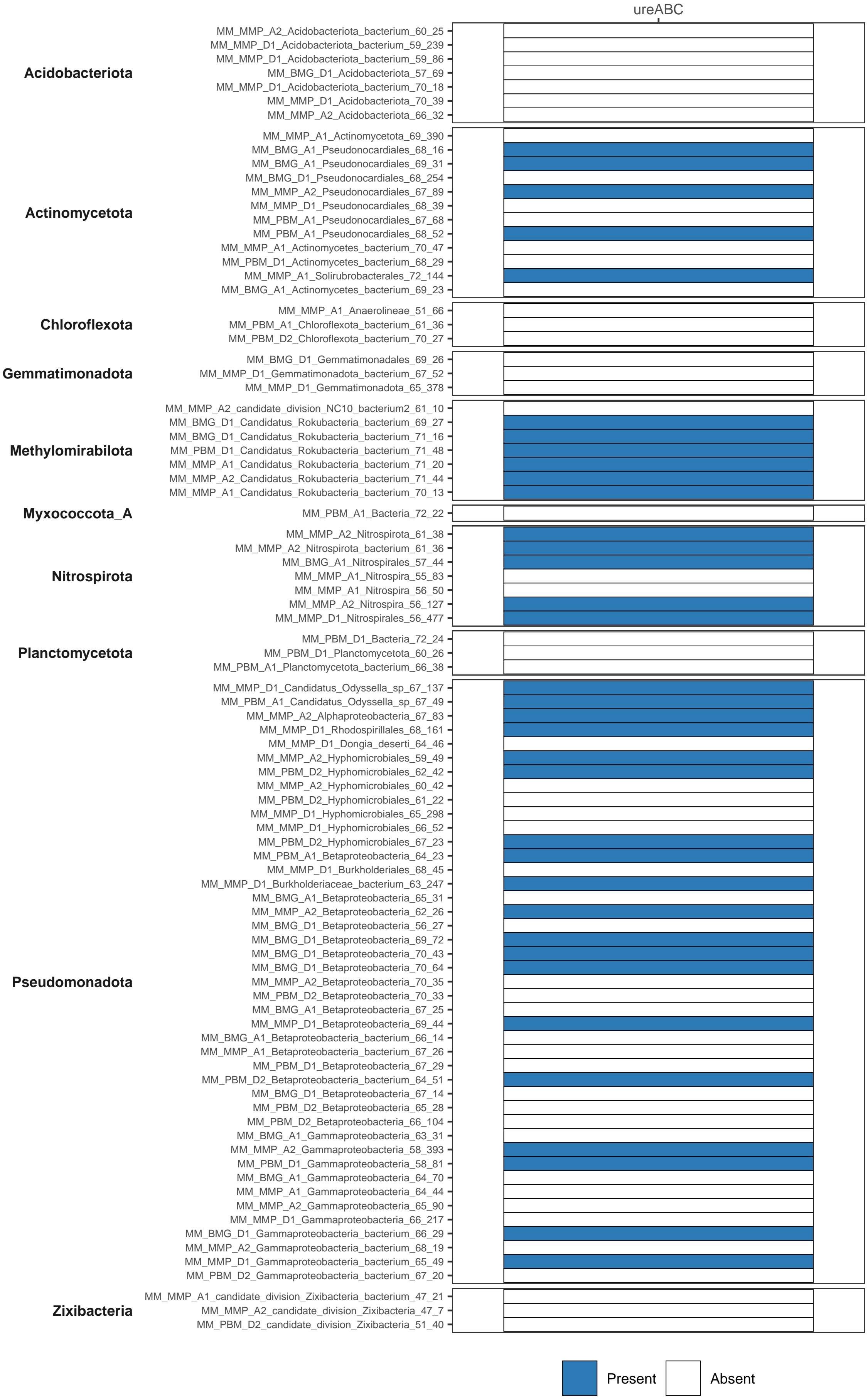

### Figure S4

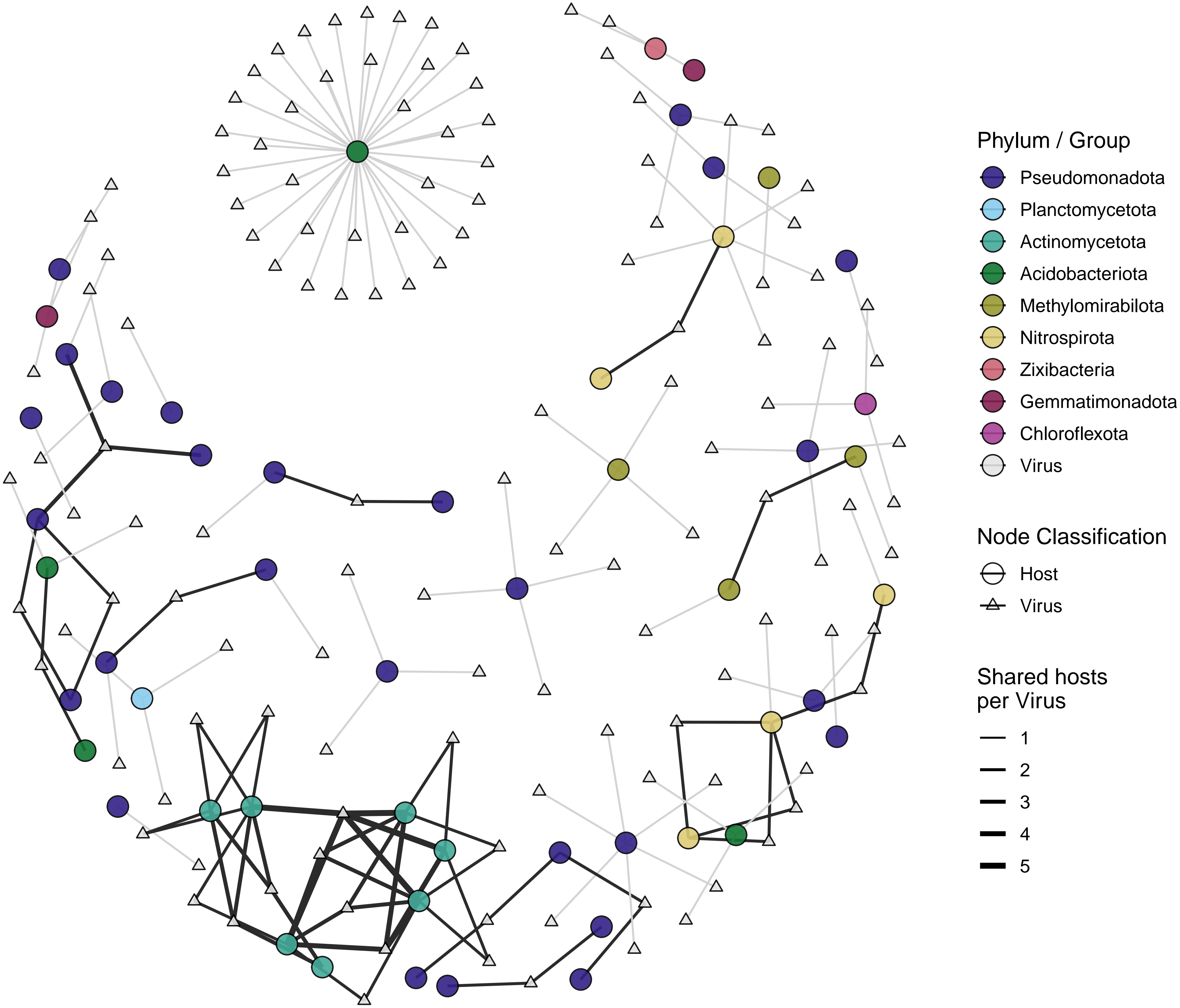

Phylum / Group
Pseudomonadota
Planctomycetota
Actinomycetota
Acidobacteriota
Methylomirabilota
Nitrospirota
Zixibacteria
Gemmatimonadota
Chloroflexota
Virus
Node Classification
Host
Virus
Shared hosts per Virus
1
2
3
4
5

### Figure S5

#### Defense systems in the 89 core moonmilk MAGs

89 MAGs (80 with >=1 system); 46 subtypes with >= 5 genes in total

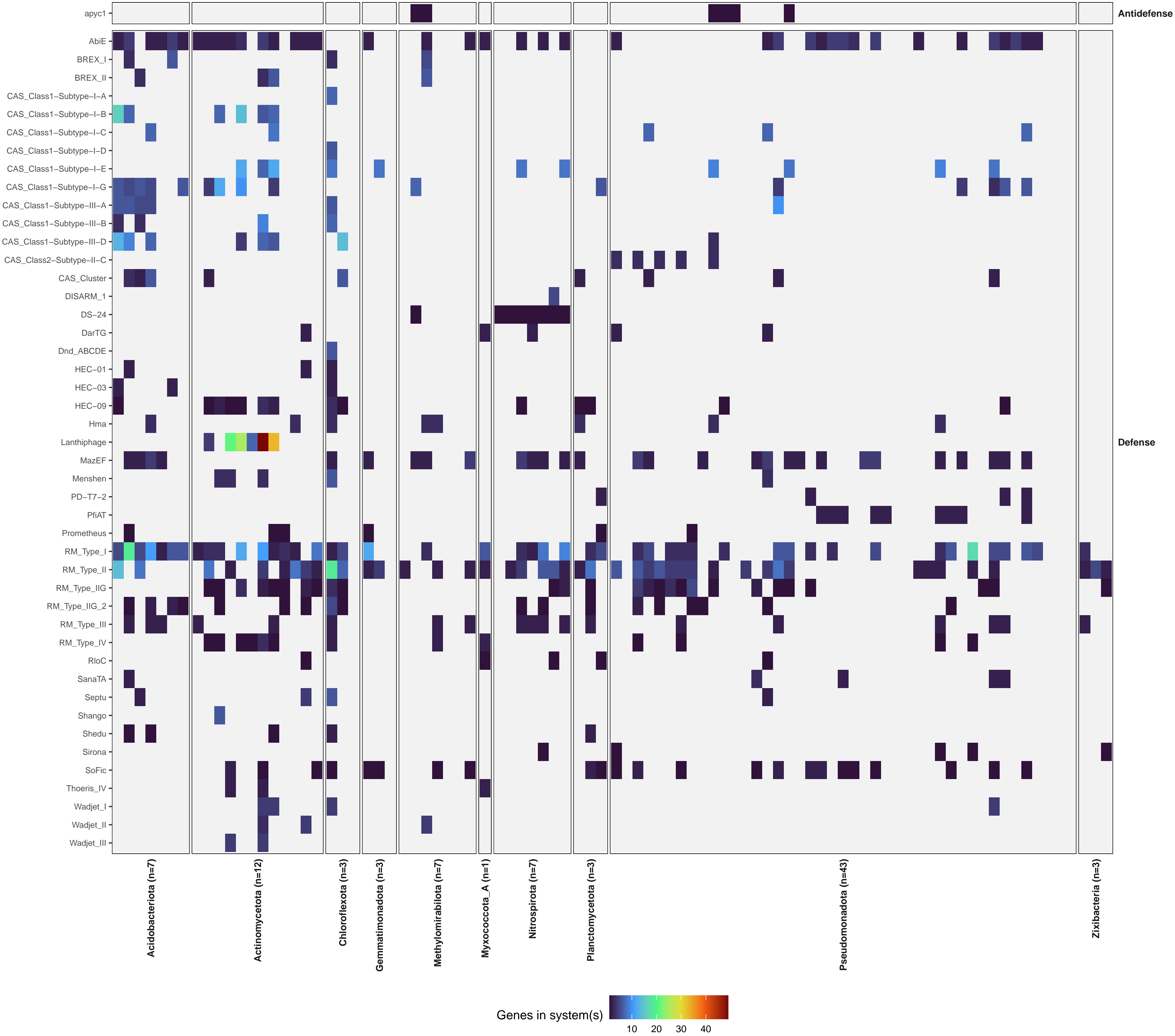
