## Supplementary material for "A microbial oasis in karstic caves: a metagenomic view of moonmilk microbiomes": Figure S1

### Hierarchical Clustering of rpS3 gene dissimilarities

Distance: Bray–Curtis (Ward.D2 Linkage)

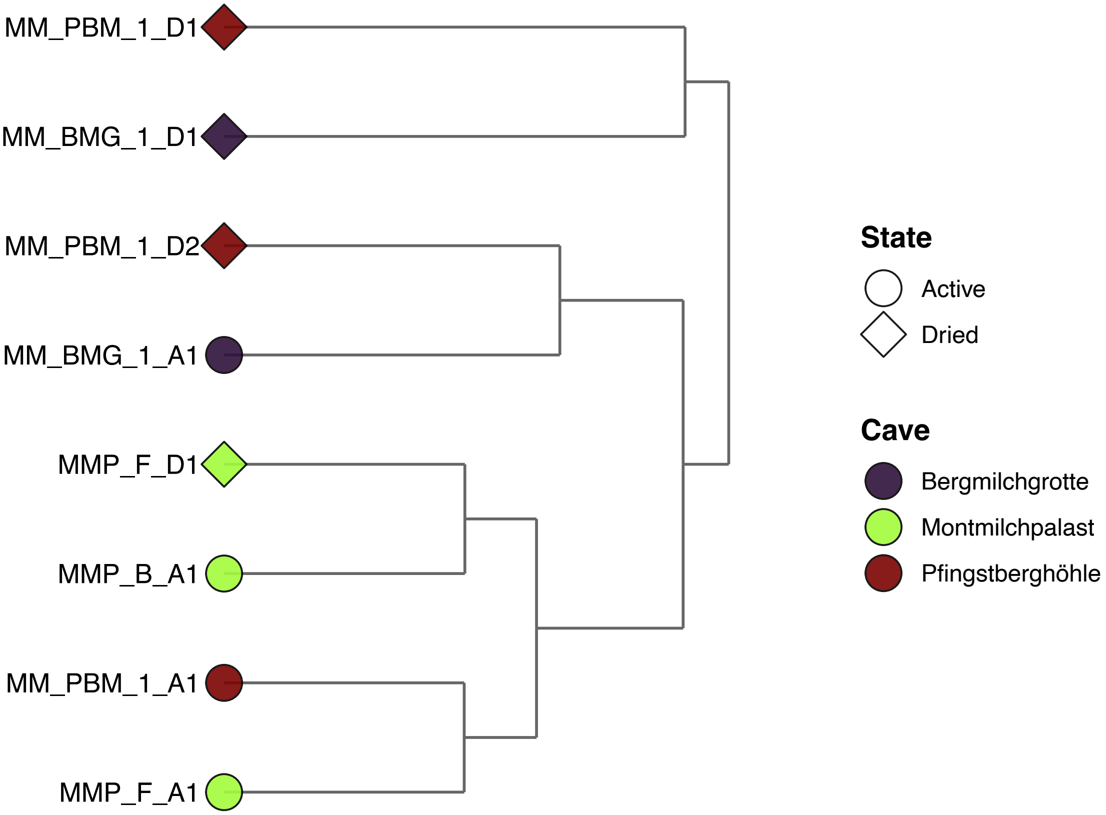

### Hierarchical Clustering of MAG dissimilarities

Distance: Bray–Curtis (Ward.D2 Linkage)

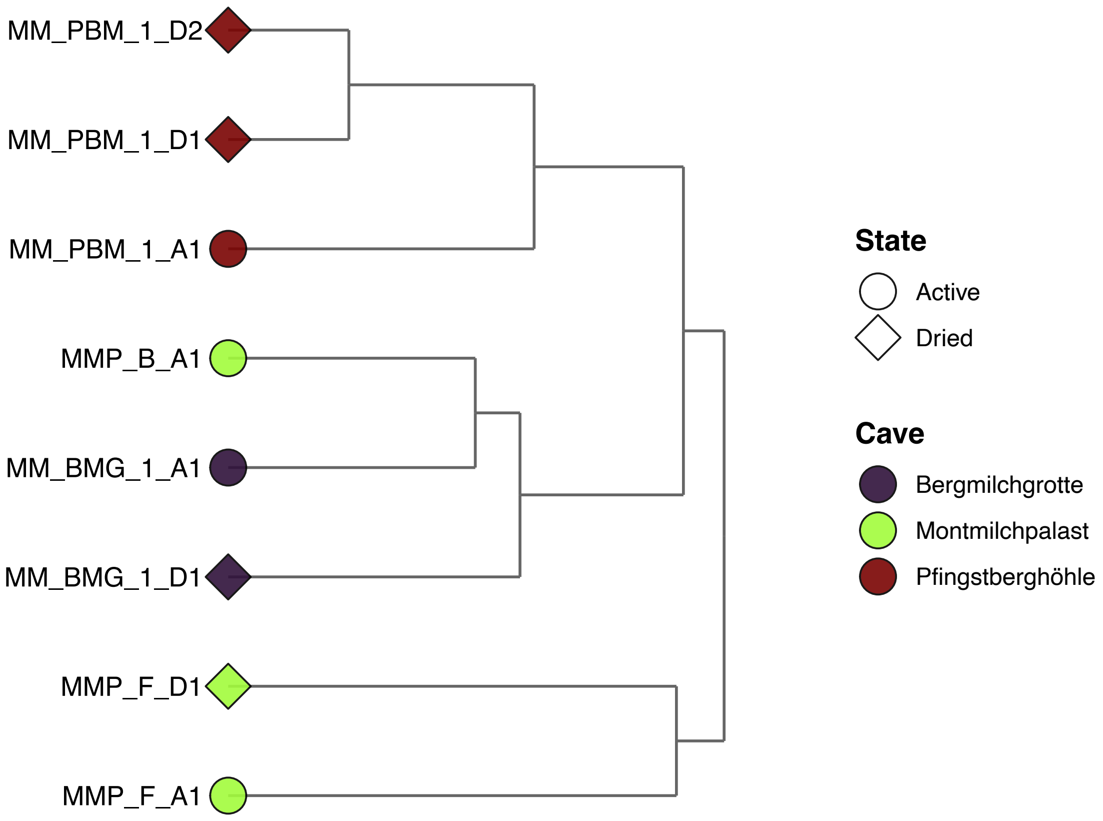
