## Supplementary material for "A microbial oasis in karstic caves: a metagenomic view of moonmilk microbiomes": Figure S6

### Auxiliary viral genes (AVGs) of viruses infecting core moonmilk MAGs

AVG probability >= 0.9, high/very high confidence; numbers in tiles = viral genomes

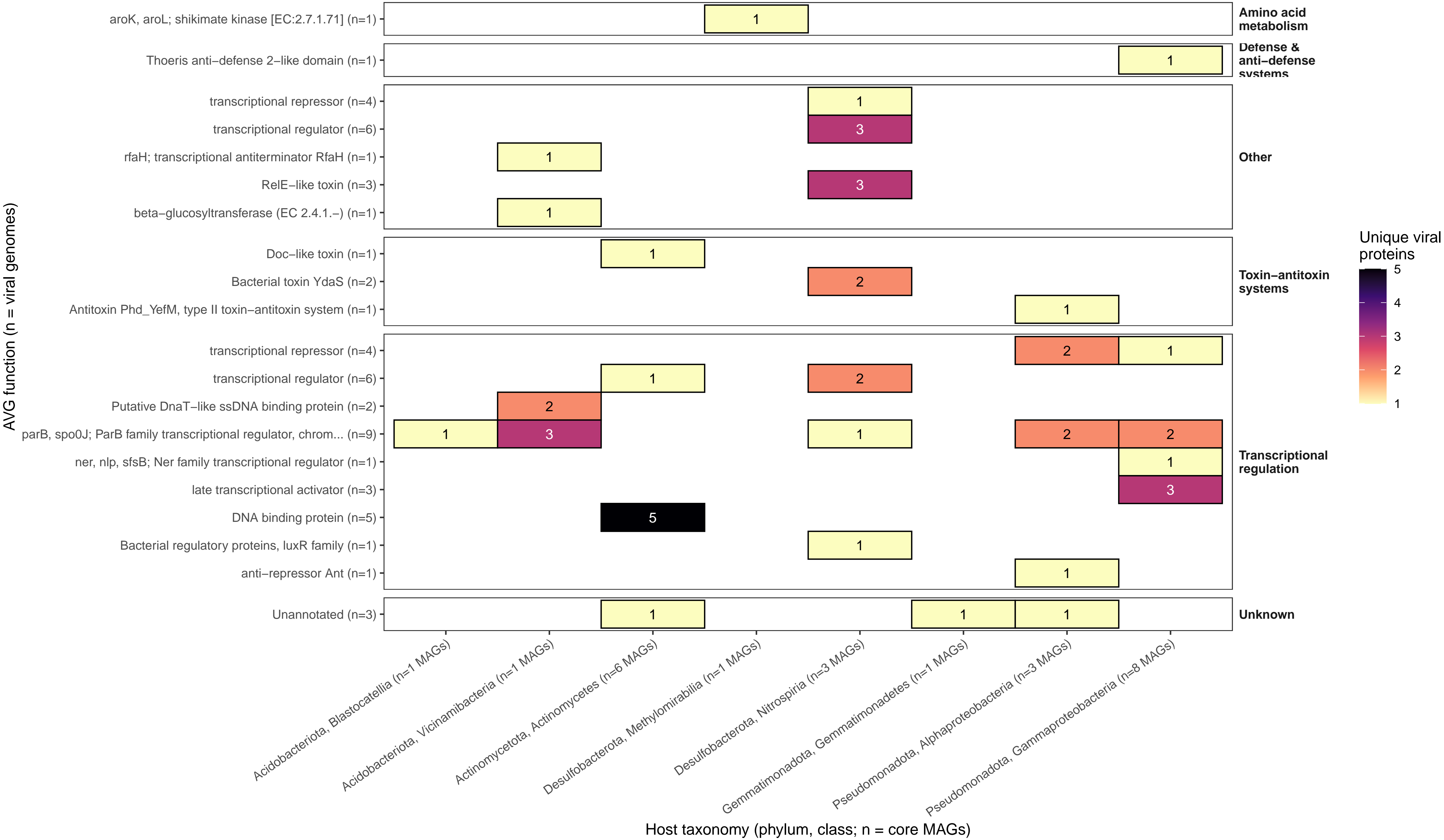
